# Masked endotoxins confound the immunostimulatory properties of maltose-binding protein used in recombinant vaccines

**DOI:** 10.64898/2026.12.13.773712

**Authors:** Christina Cayron, Justine Bailly, Laura Michoud, Vidya Manoranjitherajah, Jiao Lyu, Antonin Bourdin, Lila Delbos, Zaineb Kammoun, Patrick Brest, Magali Blaud, Guillaume Kellermann

**Affiliations:** Université Côte d’Azur, Institute for Research on Cancer and Aging, Nice (IRCAN), Centre national de la recherche scientifique (CNRS), Institut national de la santé et de la recherche médicale (INSERM), Institut Hospitalo-Universitaire (IHU) RespirERA, Fédération Hospitalo-Universitaire (FHU) OncoAge, Nice, France; Université Paris Cité, Centre national de la recherche scientifique (CNRS), Cibles Thérapeutiques et Conception de Médicaments (CiTCoM), Paris, F-75006, France; Telomium, SAS, Ivry-sur-Seine, France

**Author notes:** These authors contributed equally to this work (Magali Blaud, Guillaume Kellermann).

## Abstract

Several proteins have been reported as agonists of Toll-like receptor 4 (TLR4) or Toll-like receptor 2 (TLR2), including maltose-binding protein (MBP), polyarginine, and amyloidogenic oligomers. These activities have often been attributed to the proteins themselves after lipopolysaccharide (LPS) contamination was ruled out with polymyxin B. To reassess this interpretation, we fractionated MBP by gel filtration and characterized the polymyxin B–resistant TLR4 activity associated with MBP preparations. Yeast-derived MBP and bacterial MBP fractions with low endotoxin levels showed no detectable TLR4 activity. By contrast, LPS-associated monomeric and oligomeric MBP fractions displayed TLR4 activity, which was more resistant to polymyxin B in the oligomeric fractions. Proteinase K (PK) digestion increased sensitivity to polymyxin B and enhanced endotoxin recovery in the recombinant factor C (rFC) assay, indicating that MBP-containing complexes can impair both LPS neutralization and endotoxin quantification. MBP preparations also exhibited PK-resistant TLR2-stimulating activity, consistent with the presence of co-purified agonists. Together, these findings challenge the attribution of innate immune activation to MBP itself and highlight the limitations of polymyxin B for excluding endotoxin contamination in protein preparations. In conclusion, reclassifying MBP as a carrier of LPS and potentially other pathogen-associated molecular patterns (PAMPs) has important implications for evaluating the adjuvant properties and safety of MBP-based vaccines tested in animals and administered to humans.

## Introduction

Many proteins have been proposed to activate TLR4 and/or TLR2. These include damage-associated molecular patterns (DAMPs), maltose-binding protein (MBP) used in vaccines (1, 2), polyarginine (3), viral surface proteins (4), fungal virulence factors (5) and amyloidogenic oligomers (Aβ, tau, α-synuclein) present in neurodegenerative diseases (6–9). However, classifying proteins as bona fide Toll-like receptor (TLR) agonists often remains controversial as the inflammatory activity of several DAMPs was later traced to contaminating endotoxins (10–12). Although theoretical models suggest how some of these proteins might directly activate TLR2/4, the molecular basis of TLR2 or TLR4/MD-2 activation by many of these proposed agonists remains unresolved (4).

Nevertheless, not all reported protein agonists of TLR4 appear to be LPS artifacts, as a fungal virulence factor activates TLR4 without MD-2 (5). Several proteins have also been reported to activate TLR2/4 signaling when directly produced *in vivo* (4, 13, 7) or in eukaryotic expression systems (14, 15). However, contrary to the prevailing assumption, the involvement of bacterial components cannot be excluded even under these conditions (8, 9, 16). Highly discordant results have been reported for the TLR2/TLR4 activities of SARS-CoV-2 spike proteins produced in eukaryotes (14, 15), and variable TLR2/TLR4 ratios were observed within the same study for different viral strains (17). Moreover, the oligomeric state driving TLR activation often remains unclear (14, 18). Overall, eukaryotic production systems have not resolved the controversy.

In contrast to heterogeneous and difficult-to-characterize protein complexes, the *E. coli* MBP is a globular monomeric protein that functions as a periplasmic substrate-binding component of an ABC transporter in bacteria (19). MBP thus represents a special case of a well-structured TLR protein agonist known for its high stability and unusual resistance to protein aggregation (20). Indeed, MBP is routinely used as a purification tag and especially as a solubility-enhancing fusion partner during recombinant protein production (20). MBP appears in hundreds of well-resolved protein structures in the Protein Data Bank (PDB) (21).

MBP has also been widely used in vaccine development, where it has been reported to enhance immunogenicity (2, 22, 23). It has been primarily identified as a putative TLR4 agonist (1, 2) and sometimes also as a TLR2 agonist (24, 25). MBP preparations have been reported to activate dendritic cells *in vitro* and enhance antibody and T-cell responses during immunization (1, 2, 22). MBP fusion proteins have been reported to be self-adjuvanting and to promote Th1 polarization (25–29). MBP is present in prophylactic vaccines that have reached clinical testing (30) or regulatory approval for human use (31, 32), and has been deliberately incorporated into experimental vaccine formulations (26, 33).

Since the original identification of MBP as a putative TLR4 agonist (1), several studies have reported its adjuvant activity in various in *vitro* and *in vivo* models (2, 22, 23, 26–29). However, it remains unclear to what extent these activities reflect intrinsic MBP-mediated signaling or the presence of masked bacterial contaminants. Here, we investigated the TLR4- and TLR2-stimulating activities associated with recombinant *E. coli* MBP. Our findings challenge its classification as an intrinsic TLR4/2 agonist and implicate LPS-containing complexes that resist neutralization by polymyxin B.

## Results

### Recombinant MBP produced in bacteria, but not in yeast, exhibits potent TLR4 activity that is partially resistant to polymyxin B

First, we produced *E. coli* MBP in bacteria followed by standard amylose affinity purification. The MBP preparation activated NF-κB and IRF reporters in HEK-Dual cells overexpressing TLR4 (Figure 1A), but not in the HEK-Dual parental cell line, which nevertheless responded to STING, NOD1, and TLR3 ligands (data not shown). TLR4-dependent signaling was further supported by inhibition with CLI-095 (TAK-242). Strikingly, the purified MBP preparation displayed clear TLR4 activity at 10 ng/mL. Yet, unlike TLR4 signaling induced by free LPS, TLR4 signaling induced by this MBP preparation was mostly resistant to polymyxin B, initially suggesting that the activity could be due to the protein and not only to residual free endotoxin (Figure 1A). These results are consistent with several previous studies that attributed intrinsic TLR4 activity to recombinant MBP itself (1, 2, 22, 29).

**Figure 1.**
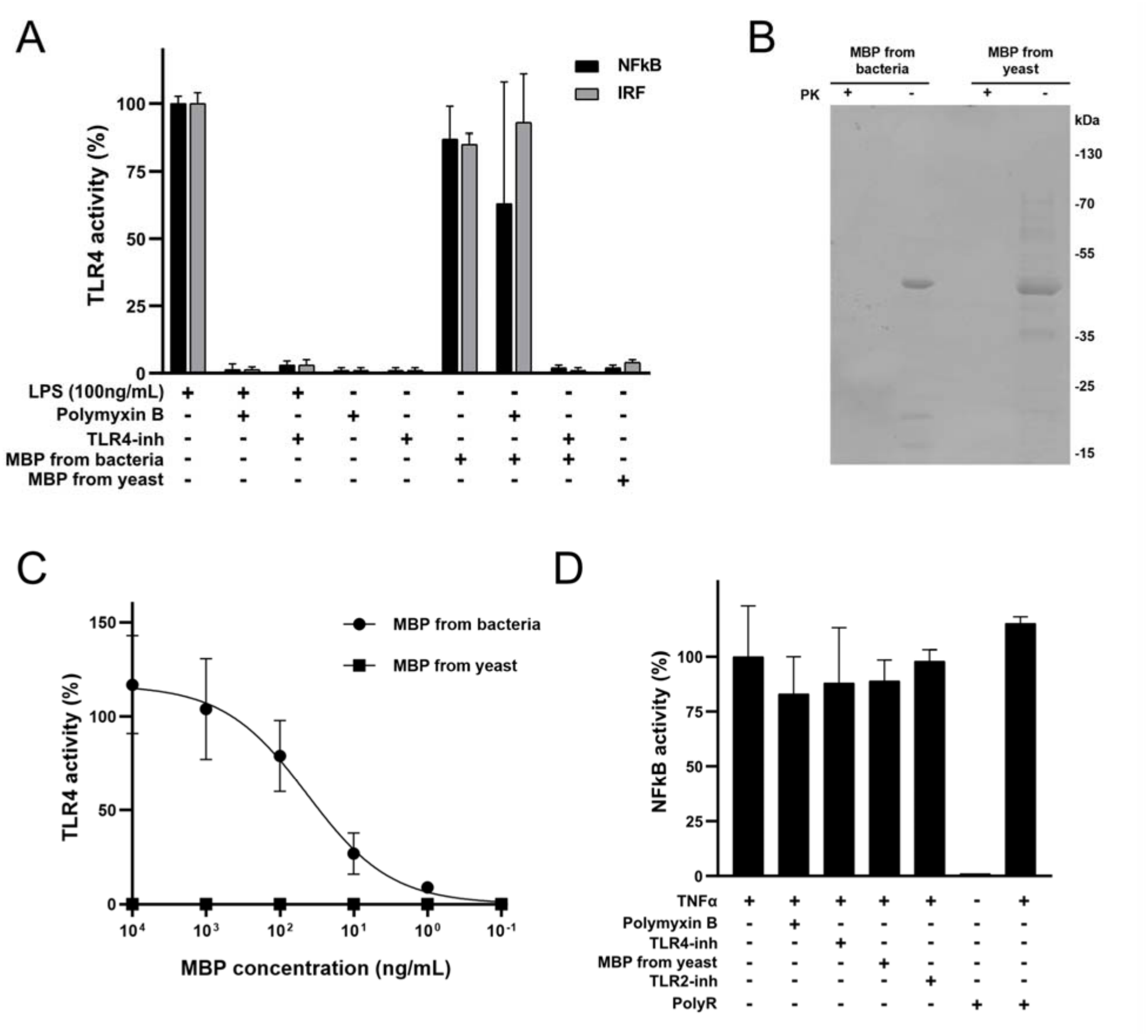
*E. coli* MBP produced in bacteria, but not in yeast, exhibits potent TLR4 activity. **(A)** HEK TLR4 reporter cells were treated with LPS (100 ng/mL) or MBP from bacteria or from yeast (200 ng/mL) in the presence or absence of the TLR4 inhibitor TAK-242 (CLI-095, 1 µg/mL) or polymyxin B (5 µg/mL). After 24 h of treatment, cell culture supernatants were collected, and NF-κB/AP-1-dependent SEAP activity and IRF-dependent luciferase reporter activity were assessed by measuring absorbance and luminescence, respectively. Results were normalized to the LPS-treated condition (set to 100%) and expressed as percentages. The data shown are means ± standard error of the mean (SEM) from three experiments. **(B**) Recombinant MBP from bacteria and yeast, with or without proteinase K treatment, was analyzed by SDS-PAGE and Coomassie blue staining. **(C)** TLR4-NF-κB dose–response curves of E. coli MBP from yeast or from bacteria. **(D)** HEK TLR4-NF-κB reporter cells were treated with TNF-α, yeast-derived MBP in the presence or absence of polymyxin B, TAK-242 (TLR4 inhibitor), or TL2-C29 (TLR2 inhibitor) to rule out non-specific inhibition of the NF-κB pathway. Poly-L-arginine (PolyR), a reported TLR4 agonist (3), was also tested for TLR4 activation.

However, we hypothesized that resistance to polymyxin B may not necessarily exclude endotoxin contamination. To address this directly, we produced the same protein in the yeast *Komagataella phaffii* (formerly *Pichia pastoris)*, which does not synthesize bacterial endotoxin. Although the *E. coli* MBP produced in yeast showed a similar apparent molecular mass by SDS-PAGE after purification (Figure 1B), it exhibited no detectable TLR4 activity, even at 100 µg/mL (Figure 1A,C). This lack of activity was not due to inhibition of reporter signaling, as yeast-derived MBP did not affect TNF-α-induced responses (Figure 1D). Although we cannot exclude that the protein produced in yeast differs from its bacterial counterpart in a posttranslational modification or in its folding state, the striking difference in TLR4 activity raised the possibility that residual bacterial LPS in the *E. coli*-derived MBP preparation could be critical to the observed response.

### MBP-associated TLR4 activity and endotoxin masking

The recombinant MBP produced in yeast potentiated LPS-induced TLR4 signaling (Figure 2A). This potentiation was not observed with TNF-α, suggesting that MBP behaves as an LPS carrier. However, this 3-fold potentiation does not explain the >10,000-fold difference in TLR4 activity between MBP produced in yeast and bacteria (Figure 1C). Moreover, preincubating yeast-produced MBP with LPS for 1 hour did not prevent polymyxin B from inhibiting TLR4 signaling, indicating that mixing yeast-derived MBP with LPS under these conditions was insufficient to confer polymyxin B resistance (Figure 2A).

**Figure 2.**
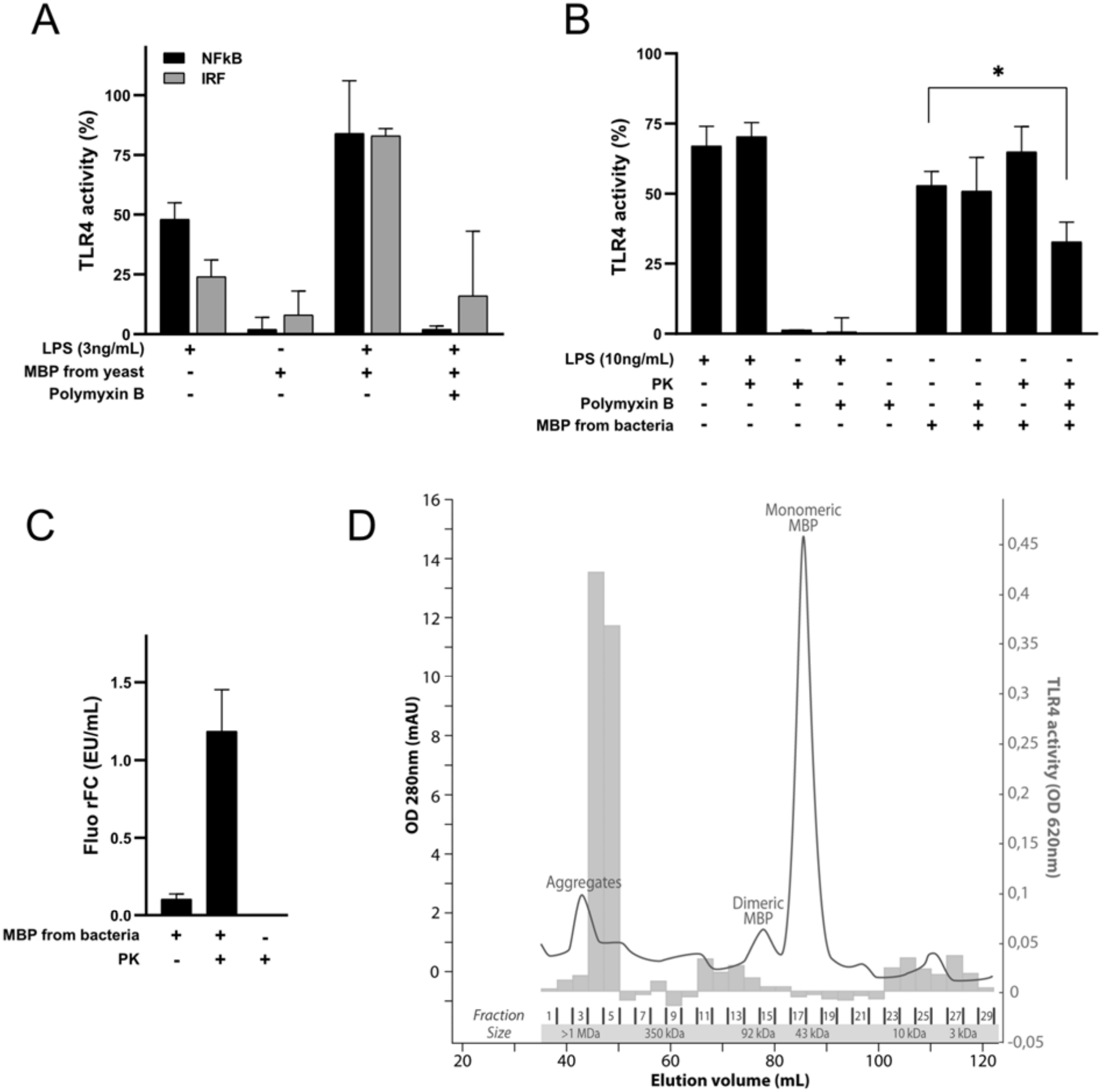
MBP-associated TLR4 activity and endotoxin recovery. **(A)** HEK TLR4 reporter cells were treated for 24 h with LPS (3 ng/mL), yeast-derived MBP, or their mixture (preincubated for 1 h), with or without polymyxin B (5 µg/mL) as indicated. NF-κB/AP-1 and IRF reporters were assessed as described in Figure 1. **(B)** HEK TLR4-NF-κB reporter cell activation after proteinase K treatment of LPS (10 ng/mL) or MBP produced in bacteria (30 ng/ml) in the presence or absence of polymyxin B (5 µg/ml). **(C**) Endotoxin levels in MBP preparations with or without proteinase K treatment were determined using a recombinant factor C (rFC) assay. Results are expressed as endotoxin units per milliliter (EU/mL). (D) Protein samples were fractionated by size-exclusion chromatography (SEC) using a Superdex S200 pg 16/600 column (Cytiva). The protein elution profile was monitored by measuring absorbance at 280 nm (line). Individual fractions were collected and assessed for TLR4-stimulatory activity using HEK TLR4-NF-κB reporter cells (bars). TLR4 activity was quantified by measuring SEAP activity and expressed as absorbance at 620 nm. Fraction numbers and estimated apparent molecular masses are indicated below the chromatogram. The expected molecular mass of monomeric MBP is 43 kDa.

To investigate whether the TLR4 activity in the bacterial MBP preparation was due to polymyxin B–resistant contaminants, we digested MBP with proteinase K (PK), which efficiently degraded this protein (Figure 1B). We used thermolabile PK produced in yeast, which was heat-inactivated at 60 °C before adding the digestion product to the TLR4 reporter cell line. Inactivated PK was not toxic to cells, and PK treatment had no detectable effect on the activity of free LPS (Figure 2B). However, digestion did not suppress TLR4 activity in the bacterial MBP samples, even though intact MBP was no longer detectable by SDS-PAGE (Figures 1B and 2B). Intact MBP is therefore not required for the strong TLR4 activity detected in the MBP preparations. Moreover, digestion occasionally increased TLR4 activity, suggesting the release of LPS trapped by the protein. Finally, after MBP digestion, polymyxin B significantly reduced TLR4 signaling (Figure 2B). This suggests that some LPS was associated with the MBP before digestion and subsequently became more accessible to polymyxin B.

Endotoxin activity was alternatively quantified with the rFC assay, which uses recombinant factor C rather than the Limulus amebocyte lysate (LAL), thereby excluding some false positives and providing more specific detection. Purified MBP from bacteria tested at 10 ng/mL yielded only 0.1 EU/mL (≈10 pg/mL). However, after proteinase K treatment, measured endotoxin activity increased 11-fold (Figure 2C), consistent with LPS–protein complexes masking endotoxin in the untreated preparation. The recovered endotoxin activity corresponds to an LPS mass of approximately 1% of the nominal MBP mass. This endotoxin content is expected in bacterial extracts, but not after purification yielding a predominant protein band by SDS-PAGE. The enrichment of endotoxin may therefore reflect an association of LPS with MBP. Since MBP is 2.8-fold larger than LPS, approximately 3% of MBP molecules would be LPS-bound.

### TLR4 activity co-fractionates with large aggregates

To clarify the nature of the TLR4 activity in the MBP preparations, the bacterial-derived MBP purified by amylose affinity chromatography was fractionated by size-exclusion chromatography (SEC). The strongest TLR4 activity was detected in fractions corresponding to very high apparent molecular masses, whereas fractions corresponding to monomeric MBP showed no appreciable TLR4 activity (Figure 2D).

To improve protein detection by SDS-PAGE, MBP was concentrated by ultrafiltration to its maximum soluble concentration before a second SEC run. The absorbance signal at 280 nm increased approximately tenfold (Figure 3A). MBP eluted mainly at its expected apparent monomeric mass (43 kDa). A second peak at 280 nm corresponded to an apparent molecular mass of 92 kDa. The protein from this second peak migrated as a single band indistinguishable from monomeric MBP upon SDS-PAGE analysis (Figure 3A,B). This suggests the presence of MBP dimers, not reported before. Finally, a third, lower-intensity peak indicated the presence of high-molecular-weight material (>680 kDa). Yet, no protein could be detected by SDS-PAGE in these fractions (Figure 3B), possibly because of SDS-resistant complexes, or heterogeneous aggregates migrating as diffuse smears.

**Figure 3.**
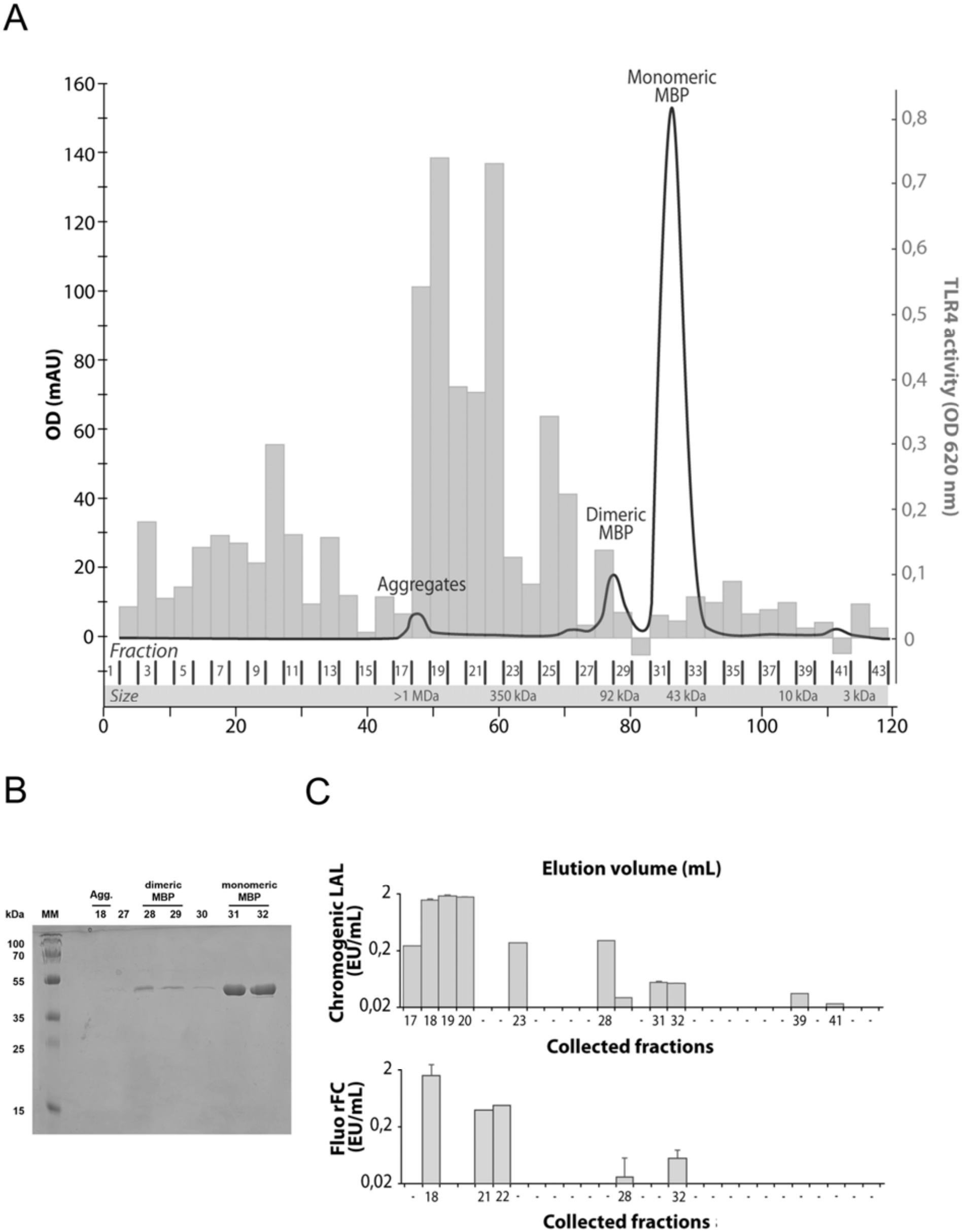
TLR4 activity co-fractionates with large aggregates. **(A)** Size-exclusion chromatography of concentrated MBP using a Superdex S200 16/600 column (Cytiva). The protein elution profile was monitored by measuring absorbance at 280 nm (line). Individual fractions were collected and assessed for TLR4-stimulatory activity using HEK TLR4-NF-κB reporter cells. TLR4 activity was quantified by measuring SEAP activity and expressed as absorbance at 620 nm (bars). **(B)** Representative SDS-PAGE analysis of the collected fractions, followed by Coomassie blue staining to visualize the protein composition of each fraction. **(C**) Endotoxin levels in the collected fractions were determined using a chromogenic LAL assay and a recombinant factor C (rFC) assay. Results are expressed as endotoxin units per milliliter (EU/mL).

Although the 280-nm elution profile was similar, the TLR4 activity of the concentrated sample was distributed across a broader range of apparent molecular masses (Figure 3A). We quantified endotoxin levels by LAL and rFC assays in selected fractions displaying high or low TLR4 activity. TLR4 activity generally tracked measured endotoxin levels, but not the MBP content or its apparent dimeric state (fraction 29). Both TLR4 activity and endotoxin levels were elevated in the high-molecular-weight fractions (fraction 18), intermediate near the leading edge of the dimer peak (fraction 28), and low at the trailing edge of the dimer peak (fraction 29) and in monomeric MBP (fractions 31–32) (Figure 3A,C).

### MBP oligomerization is associated with polymyxin B resistance, whereas monomeric fractions with low endotoxin levels lack detectable TLR4 activity

To improve resolution around monomeric MBP and assess whether oligomers also form without long-term storage, we produced a new MBP batch by amylose affinity chromatography and then fractionated the eluate on a Superdex 75 column (Figure 4A). The oligomeric fractions contained high levels of endotoxin, whereas the monomeric MBP fraction contained 200-fold less endotoxin and showed little or no TLR4 activity above background (Figure 4A,B). The TLR4 activity of the dimer/oligomer-containing fractions was strongly reduced by the specific TLR4 inhibitor CLI-095 or by proteinase K, but only partially inhibited by polymyxin B (Figure 4C).

**Figure 4.**
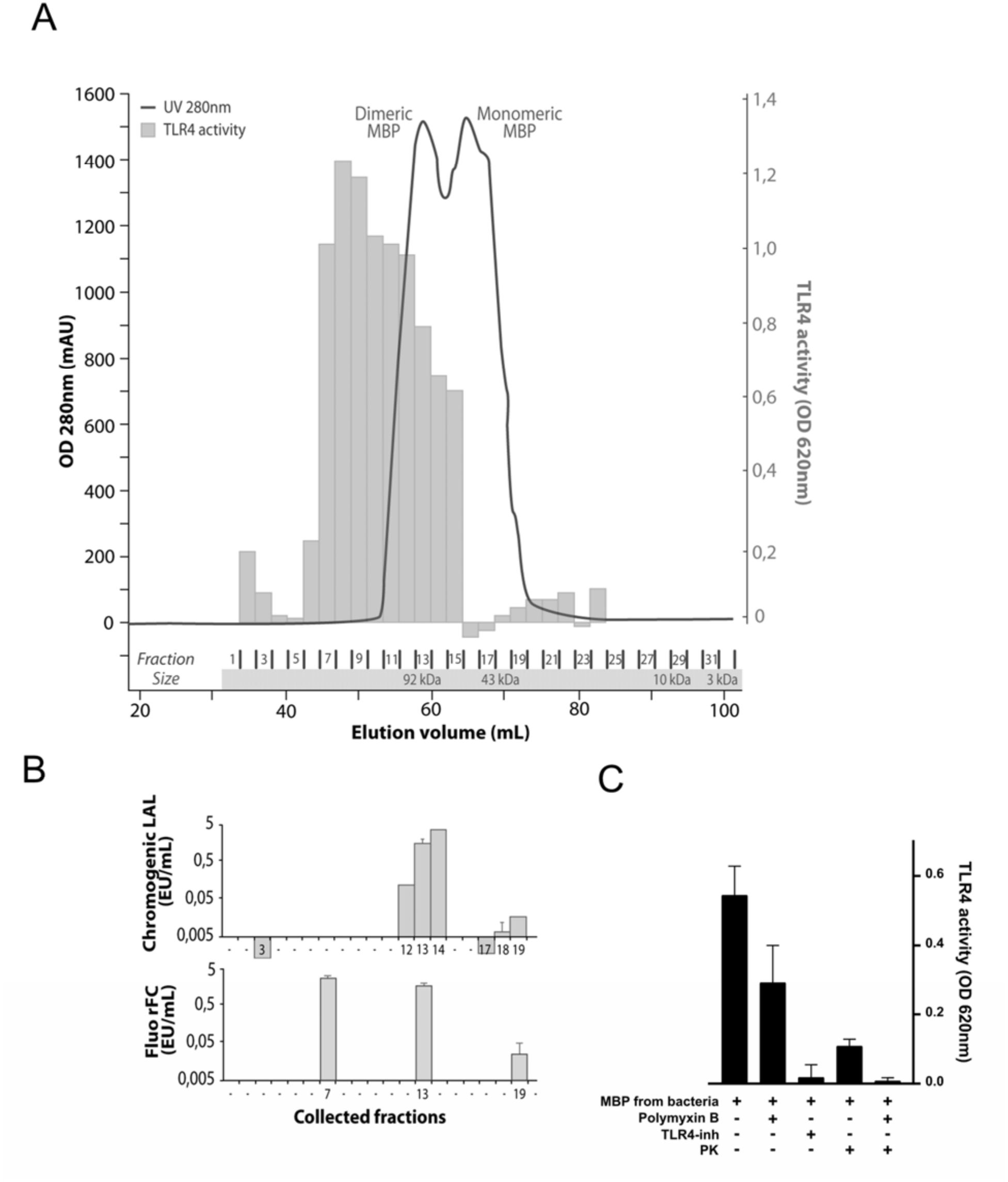
Oligomeric MBP fractions contain endotoxin and exhibit partially polymyxin B–resistant TLR4 activity. **(A)** MBP produced in *E. coli* was fractionated by size-exclusion chromatography (SEC) using a HiLoad 16/600 Superdex 75 pg column (Cytiva). The protein elution profile was monitored by measuring absorbance at 280 nm (line). Individual fractions were collected and assessed for TLR4-stimulatory activity using HEK TLR4-NF-κB reporter cells. TLR4 activity was quantified by measuring SEAP activity and expressed as absorbance at 620 nm (bars). **(B**) Endotoxin levels in the collected fractions were determined using a chromogenic LAL assay (upper graph) and a recombinant factor C (rFC) assay (lower graph). Results are expressed as endotoxin units per milliliter (EU/mL). **(C)** TLR4 activity of MBP fractions 11–13 following the indicated treatments.

These results suggest that MBP oligomer-containing fractions contain biologically active LPS and are partially resistant to polymyxin B.

### TLR4 activity in monomeric MBP fractions

To more clearly separate monomeric MBP from aggregates, we produced MBP as a fusion protein with the variable domain of a heavy-chain-only antibody (VHH), released MBP by TEV protease cleavage, and then fractionated MBP by two consecutive gel filtration steps to obtain monomeric MBP without detectable oligomers (Figure 5A). However, the elution profile exhibited a shoulder (Figure 5A), which could reflect heterogeneity within the monomeric MBP population. Indeed, fraction 17 at the monomer peak displayed TLR4 activity that was reduced by polymyxin B, whereas the trailing-edge fractions showed almost no activity (Figure 5B). This suggests that LPS or lipid A may associate with monomeric MBP, accounting for the TLR4 activity detected within the monomer peak. Notably, the endotoxin level in the most active monomeric fraction was only 0.1 EU/mL by the rFC assay. Together, these results suggest that monomeric MBP fractions can contain LPS yet remain largely polymyxin B–sensitive (Figure 5B), in contrast to oligomer-containing fractions (Figure 4C). As in the previous batches, high TLR4 activity was also detected in fractions with higher apparent molecular masses; however, activity in fractions without a detectable protein peak was strongly reduced by polymyxin B (Figure 5B).

**Figure 5.**
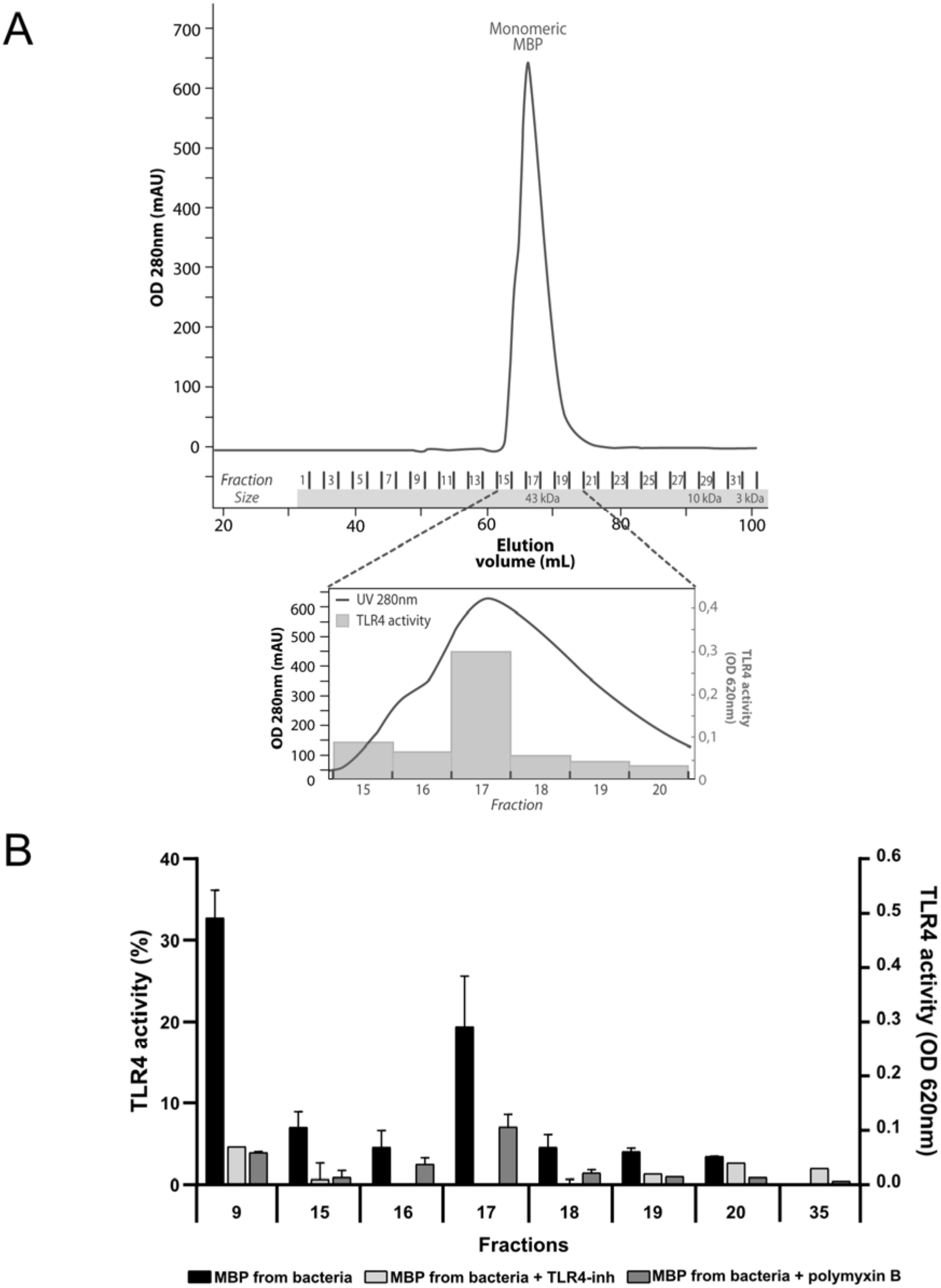
TLR4 activity in monomeric MBP fractions. **(A)** The MBP–VHH fusion protein was purified by amylose affinity chromatography, followed by TEV-mediated cleavage and subsequent SEC on a Superdex S200 pg 16/600 column. The MBP was then reconcentrated and fractionated on a HiLoad 16/600 Superdex 75 pg column (Cytiva). The protein elution profile was monitored by measuring absorbance at 280 nm (line) and showed a major elution peak corresponding to monomeric MBP. Fractions 15–20 were tested for TLR4-stimulatory activity using HEK TLR4 reporter cells (bars). **(B**) TLR4 activity in selected fractions with or without the TLR4 inhibitor or polymyxin B.

In summary, across three independent batches, the monomeric MBP fractions with low endotoxin levels showed little or no detectable TLR4 activity. TLR4 activity in the bacterial MBP preparations was associated with endotoxin-containing fractions of different apparent sizes and sensitivities to polymyxin B.

### MBP preparations also exhibit TLR2-stimulating activity

Some studies have suggested that MBP is also a TLR2 agonist (24, 25). Interestingly, recombinant MBP purified from yeast by standard amylose affinity chromatography activated TLR2, but the response was much lower than that induced by the bacterial MBP preparation (Figure 6A). This suggests that the TLR2 activity associated with the MBP from bacteria is mostly due to co-purified contaminants. Consistent with this interpretation, the distribution of TLR2 activity across fractions was similar to that of TLR4 activity. TLR2 activity was mostly detected in the high-molecular-weight fractions and in contaminated dimeric or monomeric fractions, whereas fractions with low endotoxin levels displayed little or no TLR2 activity (Figure 6B).

**Figure 6.**
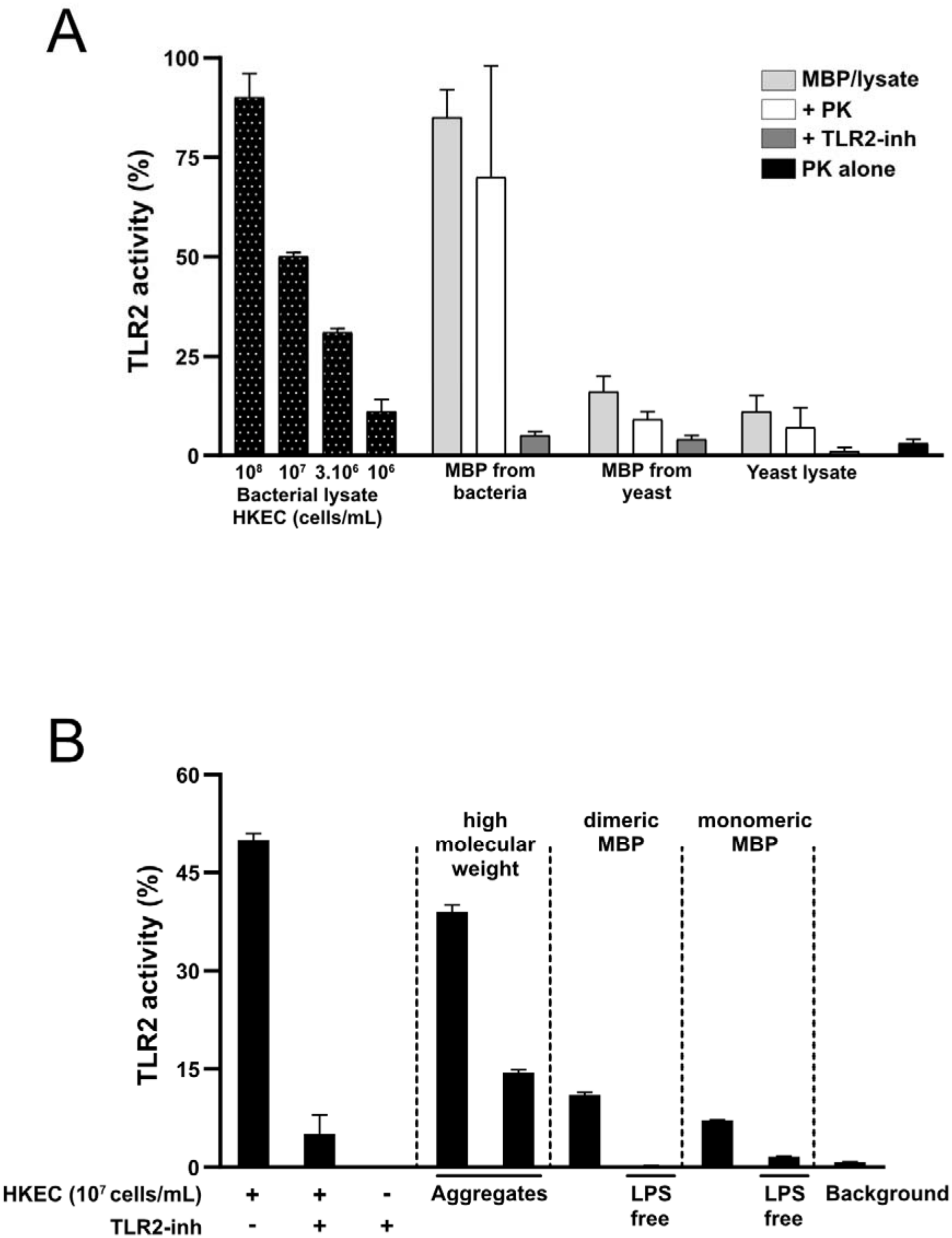
TLR2-stimulating activity associated with MBP preparations. **(A)** HEK-TLR2 reporter responses to recombinant *E. coli* MBP produced in bacteria or yeast and to bacterial or yeast lysates, with the indicated treatments. **(B**) TLR2-stimulating activity in fractions of the bacterial MBP preparation.

The lysate of the yeast strain used for MBP expression showed no detectable TLR4 activity, but exhibited weak TLR2-stimulating activity that was partially resistant to proteinase K (Figure 6A). Notably, TLR2-stimulating activity appeared higher in the yeast-derived MBP preparation than in the yeast lysate (Figure 6A), suggesting that MBP purification can enrich for yeast-derived TLR2-stimulating components identified as zymosan/chitin oligomers (34).

## Discussion

Our analyses support the reclassification of MBP as an LPS carrier, similar to chaperones (11, 23, 35). This reassignment has implications for assessing the adjuvanticity and safety of MBP-based vaccines tested in animals (2, 22, 26) and administered to humans (30–32). Indeed, despite advanced purification processes, endotoxin can escape detection by conventional endotoxin assays in recombinant protein preparations (36), and TLR-stimulating impurities have been detected in therapeutic protein products (37). Previous studies have reported producing recombinant MBP with low residual endotoxin levels after affinity chromatography, sometimes followed by polymyxin B–based endotoxin removal (1, 25). Our findings indicate that such methods may be insufficient to eliminate TLR-stimulating contaminants, especially when the MBP is produced in prokaryotic systems. In fact, ultrafiltration through 100-kDa molecular-weight cutoff (MWCO) membranes, previously used to remove residual free endotoxins (27), could enrich, rather than remove, the polymyxin B–resistant high-molecular-weight LPS–protein complexes described here.

Incubating LPS with yeast-derived MBP failed to reproduce the polymyxin B resistance observed in bacterial MBP oligomer-containing fractions. This suggests that the formation of such complexes may involve a denaturation/aggregation step during production. Our analysis of different batches suggests a model in which endotoxins may first bind to monomeric MBP and then favor the oligomerization of misfolded proteins. The resulting oligomers may subsequently form larger aggregates. Such LPS–MBP complexes could account for the high levels of LPS associated with MBP oligomers after purification, the underestimation of endotoxin levels by the rFC assay and the observed resistance to polymyxin B, which was reduced by proteinase K digestion. This mechanism could also contribute to the reported differences in adjuvant activity between MBP fused to an antigen and MBP simply mixed with it (2). Such aggregates may escape detection by gel filtration analysis when only a small fraction of the total protein is trapped into heterogeneous complexes distributed across a broad size range (38, 7).

Interestingly, the TLR activity of α-synuclein or S100A9 critically depends on their oligomeric state (6, 7, 18) and amyloidogenic protein aggregates colocalize with bacterial contaminants naturally present in the brain (8, 9). Therefore, TLR2/4 signaling potentiated by misfolded protein oligomers may not be understood solely as an artefact of *in vitro* studies, but may also reflect physiologically relevant processes. Some proteins carry LPS and can potentiate the activity of trace amounts of endotoxin (11, 35), possibly by facilitating LPS internalization and endosomal signaling (39–41). However, eukaryotic production systems do not, by themselves, distinguish direct TLR2/4 activation by a protein agonist from potentiation of trace bacterial contaminants.

Polymyxin B is often used as a complementary approach to address the limitations of the LAL assay (37), and resistance to polymyxin B has been interpreted as evidence of intrinsic TLR4 activity of MBP (1, 29, 25). However, our in-depth characterization of the innate immune properties of MBP argues against its classification as an intrinsic TLR4 agonist and suggests that co-purified components also contribute to its apparent TLR2 activity. Polyarginine has also been described as a TLR4 agonist after controlling its activity with polymyxin B (3), yet we detected no TLR4 activation with this polymer (Figure 1D). Thus, caution remains warranted before classifying a candidate protein as a genuine TLR agonist. Several other proposed TLR2/4 protein agonists validated with similar controls requires re-evaluation.

Although LAL/rFC assays and polymyxin B treatment remain useful for detecting or neutralizing accessible endotoxin, these methods may fail to detect or neutralize endotoxin associated with protein aggregates and therefore cannot, on their own, establish the absence of endotoxin contamination. Cell-based reporter assays combined with PK treatment also require careful interpretation, as PK may both reduce a protein-mediated carrier effect and release sequestered LPS. Depending on the experimental conditions, these opposing effects may result in a net increase, a net decrease, or no apparent change in the measured response if they offset each other. Consequently, protein preparations apparently displaying TLR2 or TLR4 activity should undergo comprehensive characterization before such activity can be attributed to the protein itself.

## Author contributions

G.K., M.B., and P.B. conceived the study and designed the experiments. C.C. and A.B. performed the cell-based assays. C.C and V.M. performed endotoxin measurements. G.K., J.B., L.M., J.L., L.D. and Z.K. contributed to recombinant protein production, purification and biochemical characterization. L.M. performed the production and purification of the MBP–VHH fusion protein. C.C., P.B. M.B. and G.K. analyzed and interpreted the data. P.B., M.B. and G.K. supervised the research and secured funding. G.K. wrote the original manuscript with contributions from C.C., J.B., P.B. and M.B. All authors critically reviewed the manuscript and approved its final version. M.B. and G.K. contributed equally to this work.

## Data availability

The data supporting the findings of this study are available from the corresponding author upon reasonable request.

## Materials and methods

### Recombinant MBP expression and purification in bacteria and yeast

DNA encoding MBP (malE, pMAL-c2; New England Biolabs) was cloned into a pET-MBP vector and expressed in *E. coli* BL21(DE3) grown in LB at 30 °C; expression was induced at an OD₆₀₀ of 0.6 with 0.1 mM IPTG for 2 h. The same sequence was cloned into the GAP1 vector and expressed intracellularly after genomic integration into *Komagataella phaffii* (formerly Pichia pastoris) strain BG10 (ATUM). Bacteria were lysed by sonication and yeast cells by glass-bead disruption. MBP was purified from clarified lysates by amylose affinity chromatography (5-column-volume PBS wash and elution with PBS containing 10 mM maltose), sterilized by 0.2-µm filtration, and stored at −80 °C. Affinity-purified MBP was fractionated by size-exclusion chromatography in PBS using a Superdex S200 16/600 column or an S75 16/600 column (Cytiva).

Protein concentrations were determined by absorbance at 280 nm using a UVmc2 spectrophotometer (SAFAS).

### Purification of MBP from an MBP–VHH fusion protein

The variable domain of a heavy-chain-only antibody (VHH) was expressed using the pETm40 vector. The fusion protein comprised an N-terminal MBP tag, a TEV protease cleavage site, and the VHH. Expression was carried out in *Escherichia coli* SHuffle® (New England Biolabs, Ipswich, MA, USA) at 30 °C in LB medium (Sigma) supplemented with kanamycin (100 μg·mL^-1^). Recombinant protein expression was induced by the addition of 0.5 mM isopropyl β-D-1-thiogalactopyranoside when the cell culture reached an OD_600_ of 0.6–0.8. Cell cultures were further incubated for 20 h at 18 °C and then harvested by centrifugation. Pellets were resuspended in buffer A (20 mM Tris-HCl pH 7.5, 100 mM NaCl) supplemented with EDTA-free protease inhibitors (Roche). Cells were lysed by sonication and the lysate was centrifuged for 20 minutes at 20,000 rpm (Beckman Coulter, rotor JA25.5). The supernatant was loaded onto amylose resin (New England Biolabs) in batch mode. The resin was pre-equilibrated with 10 resin volumes of buffer A and the fusion protein was eluted with 1 resin volume of buffer B (20 mM Tris-HCl pH 7.5, 100 mM NaCl, 20 mM maltose). Eluted fractions were analyzed by SDS-PAGE. Protein samples were then cleaved with recombinant His6-tagged TEV protease at a protease-to-protein mass ratio of 1:100 for 20 h at 4 °C with agitation. Cleavage efficiency was verified by SDS-PAGE. MBP (42 kDa) was then separated from the VHH (14 kDa) by size-exclusion chromatography on a HiLoad 16/600 Superdex 200 column (Cytiva) using buffer A. Elution was monitored by absorbance at 280 nm. Recombinant MBP was stored at −80 °C.

### Proteinase K digestion

Thermolabile proteinase K digestions (New England Biolabs, Ipswich, MA, USA; Cat. No. P8111S) were performed at an enzyme-to-substrate ratio of 1:50 (w/w) for 2 h at 37 °C, followed by 10 min at 60 °C.

### Cell lines and TLR reporter assays

HEK-Dual parental, HEK-Dual hTLR4, and HEK-Blue hTLR2 cells (InvivoGen) were maintained in DMEM supplemented with 10% heat-inactivated fetal bovine serum (FBS) and Normocin at 37

°C in a humidified atmosphere containing 5% CO₂. HEK-Dual parental cells were used as a negative control. For stimulation assays, 3 × 10^4^ cells per well were seeded in 96-well plates in DMEM containing 10% endotoxin-free FBS, heat-inactivated at 70 °C for 20 min. The TLR4 inhibitor TAK-242 (CLI-095, 1 µg/mL) and the TLR2 inhibitor TL2-C29 (250 µM), both from InvivoGen, were added 30 min before stimulation. After 24 h, culture supernatants were collected to assess reporter gene activity. NF-κB/AP-1 activation was monitored through the expression of a secreted embryonic alkaline phosphatase (SEAP) reporter gene, whereas IRF-dependent signaling was assessed using a luciferase reporter gene. SEAP activity was measured using QUANTI-Blue™ (InvivoGen), while luciferase activity was quantified using QUANTI-Luc™ (InvivoGen), according to the manufacturer’s instructions. QUANTI-Blue™ was selected for SEAP detection because yeast lysates directly hydrolyzed *p*-nitrophenyl phosphate (pNPP), interfering with the corresponding colorimetric assay (data not shown). HEK-Blue hTLR2 cells were assessed using the SEAP reporter only.

### Reagents

Endotoxin activity was quantified using the ToxinSensor™ Chromogenic LAL Endotoxin Assay Kit (GenScript, USA) and the SAFENSURE™ Recombinant Factor C (rFC) Endotoxin Detection Kit (ACROBiosystems), according to the manufacturers’ instructions. Endotoxin activities were determined using standard curves and expressed in endotoxin units per milliliter (EU/mL). Lipopolysaccharide (LPS) from Escherichia coli O26:B6 was obtained from Sigma-Aldrich (Cat. No. L8274; CAS No. 93572-42-0). Polymyxin B (sulfate) was purchased from Cayman Chemical (Cat. No. 14157). Recombinant human TNF-α (expressed in E. coli; PromoKine, Cat. No. C-63719) was tested at 2 ng/mL. The LPS preparation showed LAL activity equivalent to approximately 27% of its nominal mass, based on the assay calibration. Poly-L-arginine hydrochloride (15,000–70,000 Da; Sigma-Aldrich, Cat. No. P7762) was tested at 20 µM.

